# TDMDErnie: Motif-Aware RNA Language Modeling with Weak Supervision for Target-Directed miRNA Degradation Prediction

**DOI:** 10.64898/2026.12.21.775852

**Authors:** Lin Li, Lu Li, Pei Zhuang, Mingyi Xie, Rui Yin

**Affiliations:** Department of Health Outcomes & Biomedical Informatics, College of Medicine, University of Florida, Gainesville, Florida, USA; Department of Biochemistry and Molecular Biology, College of Medicine, University of Florida, Gainesville, Florida, USA; Department of Pharmaceutics, University of Florida, Gainesville, Florida, USA

**Keywords:** TDMD, microRNA, RNA Language Model, Deep Learning, Motif-aware Pre-training

## Abstract

**Motivation:** Target-directed miRNA degradation (TDMD) is a critical post-transcriptional mechanism regulating miRNA levels, primarily driven by extensive pairing at the miRNA 3’ region. Despite its biological significance, computational identification of TDMD targets remains challenging due to the complexity of miRNA-target pairing architectures and the scarcity of experimentally validated interactions. Existing methods rely primarily on rigid, threshold-based rules, which often fail to capture complex, non-linear sequence features. To address these challenges, we proposed TDMDErnie, a motif-aware RNA language modeling framework integrating weak supervision and biologically guided domain-adaptive pre-training for TDMD prediction under data-scarce conditions.

**Results:** We constructed a large-scale heuristic-labeled dataset using established TDMD-associated pairing criteria and developed a motif-aware pre-training strategy incorporating single-side paired motif masking and an auxiliary cross-prediction objective to capture intermolecular sequence dependencies. On the heuristic-labeled dataset, TDMDErnie achieved an AUROC of 0.896, outperforming the strongest baseline RNA language model by 0.077, with consistent performance across four species (AUROC: 0.872-0.921). Ablation analyses demonstrated that cross-sequence attention contributed the greatest performance improvement, while RNA-type indicators and motif-aware pre-training provided additional gains. On 94 experimentally validated miRNA-trigger pairs, TDMDErnie correctly identified 53 of 61 validated TDMD interactions (sensitivity = 0.869), outperforming two published rule-based approaches. Attention analysis further revealed enrichment in the miRNA seed and trigger RNA 3′ compensatory regions, consistent with established TDMD mechanisms. These findings demonstrate the potential of integrating biological knowledge with RNA language modeling to characterize TDMD-associated pairing patterns and support future computational identification of TDMD triggers.

**Availability and Implementation:** The source code of TDMDErnie and implementation guides are available at https://github.com/UF-HOBI-Yin-Lab/TDMDErnie.

## Introduction

MicroRNAs (miRNAs) are ∼22 nucleotide (nt) non-coding RNAs that repress gene expression post-transcriptionally by binding to complementary sites on target messenger RNAs (mRNAs), most commonly within 3′ untranslated regions (3′ UTRs) [1]. Previous studies have indicated that mature miRNAs are incorporated into Argonaute (AGO) proteins, forming the core of the RNA-induced silencing complex (RISC) [2]. Once assembled, the RISC recognizes the target mRNAs through sequence complementarity and typically induces translational repression and/or promotes mRNA destabilization and decay. This miRNA-mediated gene regulation is essential for nearly all developmental processes and numerous human diseases [1, 3, 4]. While miRNA-mediated gene regulation is well studied, the mechanisms governing the decay of miRNAs themselves remain less understood. The primary pathway driving this decay in animals has recently been identified as Target-Directed miRNA Degradation (TDMD) [5]. In canonical miRNA-target interactions, a miRNA binds a target RNA and represses it. In TDMD, specific target RNAs, which are often referred to as trigger RNAs, initiate the miRNA decay process [6–8]. These trigger RNAs typically exhibit extensive complementarity to the miRNA, particularly involving both the miRNA seed region (nucleotides 2–8 from the 5′ end) and the miRNA 3′ region (∼nucleotides 12/13–23 from the 5′ end) [6]. The unique pairing architecture recruits the ZSWIM8 ubiquitin ligase complex to the RISC, leading to the polyubiquitination and proteasomal degradation of the AGO protein [2]. The loss of AGO protein leaves the miRNA susceptible to cellular nucleases, thereby promoting miRNA decay process [9, 10].

Despite increasing recognition of TDMD as an important post-transcriptional regulatory mechanism, relatively few endogenous miRNA-trigger interactions have been experimentally validated. Early studies identified several biologically important TDMD interactions. Kleaveland demonstrated that *Cyrano* triggers the degradation of miR-7 in *vivo* in mice and in human cells [11]. Ghini et al. showed that *Serpine1* induces the decay of miR-30b/c in mammalian fibroblasts [12]. Bitetti et al. identified a target-directed miRNA degradation event involving *Nrep* and miR-29, which was validated in *vivo* in both zebrafish and mouse [13]. While these studies established the foundation for understanding TDMD in *vivo*, validated endogenous miRNA-trigger pairs remain limited, and linking TDMD-regulated miRNAs to their cognate trigger RNAs remains a major challenge. A breakthrough came with the simultaneous discovery by Han et al. and Shi et al. that the ZSWIM8 ubiquitin ligase complex is an essential mediator of TDMD. Both groups showed that ZSWIM8 knockout stabilizes a subset of miRNAs, implicating these miRNAs as candidate endogenous TDMD substrates [9, 10]. This observation enabled more systematic identification of endogenous TDMD candidate substrates. For example, Han et al. performed small RNA sequencing across a broad panel of human and murine cell lines, and identified several miRNAs that were stabilized upon ZSWIM8 loss [10]. Concurrently, Shi et al. revealed dozens of miRNAs that increased after knocking out the ZSWIM8 in various mammalian cells, as well as *Drosophila* and *C. elegans* cells [9]. In 2023, Jones et al. discovered 57 miRNAs as direct *in vivo* TDMD substrates, defined by a statistically significant increase in the abundance of the miRNA in *Zswim8*^−*/*−^ mice [14]. These findings suggest that TDMD is a widespread regulatory mechanism across diverse biological contexts and species. Nevertheless, identifying the specific trigger RNAs responsible for the degradation of these miRNAs remains a major challenge, limiting systematic characterization of TDMD-mediated regulatory networks.

Computational approaches offer a promising strategy for identifying candidate TDMD triggers and prioritizing miRNA-target interactions for experimental validation. Existing methods primarily rely on predefined sequence-pairing criteria derived from experimentally validated TDMD interactions. For example, Li et al. systematically mined AGO-CLASH miRNA-target datasets using TDMD-associated pairing features, including seed pairing, extensive 3′ complementarity and central bulge [15]. This yielded 671 initial candidates, which were narrowed to a high-confidence set of 18 for experimental validation. Ultimately, only 11 of them were validated as functional TDMD triggers. Simeone et al. subsequently proposed a rule-based computational tool, i.e., TDMDfinder, combining sequence alignment and feature selection approaches [16]. This tool identified 37 high-confidence TDMD pairs, and 17 of them were measured and validated by RT-qPCR and small RNA sequencing. While such approaches are effective for identifying canonical TDMD targets, they may fail to capture functional interactions with non-canonical pairing architectures or more subtle structural features. For example, Hiers et al. reported a trigger RNA with minimal or non-canonical 3′-end base pairing that was still able to induce TDMD of the miR-279 family [6]. Similarly, Grimme et al. showed that a secondary site region in tts-2 can trigger the decay of miR-38 despite incomplete seed complementarity [14]. These observations indicate that TDMD does not universally require perfect seed pairing or extensive 3′ complementarity, and that reliance on rigid rule-based criteria may lead to systematic under-identification of non-canonical TDMD interactions. Moreover, these methods have never been evaluated on a common set of experimentally validated pairs, leaving their relative reliability largely uncharacterized.

Recent advances in machine learning (ML), particularly biological language models, such as DNABERT [17], RNA-FM [18], and RNAErnie [19], provide promising opportunities to overcome the rigidity of rule-based filters and enable systematic and accurate detection of TDMD. By capturing deep evolutionary and structural features from massive unlabeled RNA sequences, these models have demonstrated state-of-the-art performance across diverse downstream tasks, such as miRNA-target interaction identification [20–24], RNA secondary structure prediction [19, 25–28], and binding site detection [29–31]. However, directly applying existing RNA language models to TDMD prediction presents two major challenges. First, experimentally validated TDMD interactions remain extremely limited, restricting the availability of labeled data required for conventional supervised deep learning. Second, general-purpose RNA language models are not specifically optimized to capture the distinctive intermolecular pairing architectures underlying TDMD, particularly coordinated interactions between miRNA seed and 3′ compensatory (3′C) regions. Consequently, conventional sequence representations and random masking-based pre-training strategies may be insufficient for learning TDMD-specific interaction patterns.

To address these limitations, we developed **TDMDErnie**, a motif-aware RNA language modeling framework that combines heuristic-labeled training data with motif-aware domain-adaptive pre-training for TDMD interaction prediction. Specifically, we first constructed a large-scale, heuristic-labeled dataset from experimentally detected miRNA-target interactions using established TDMD-associated pairing criteria. We then developed a motif-aware pre-training strategy incorporating single-side paired motif masking and an auxiliary cross-prediction objective to encourage the model to learn complementary relationships between miRNAs and their trigger RNAs. Furthermore, explicit RNA-type indicators and cross-sequence interaction modeling were incorporated to capture molecular identity and intermolecular dependencies. We systematically evaluated TDMDErnie against existing language models using stratified 5-fold cross-validation, examined its performance across multiple species, and investigated the contributions of individual model components through ablation and attention analyses. Finally, we assessed its ability to distinguish TDMD from non-TDMD interactions using an independently curated benchmark of 94 experimentally validated miRNA-trigger pairs and compared its performance with published rule-based approaches. This study establishes a biologically informed deep learning framework for modeling TDMD-associated RNA interactions and provides a computational foundation for prioritizing candidate TDMD triggers for future experimental investigation. Figure 1 shows the overall pipeline of the proposed TDMDErnie framework.

**Figure 1.**
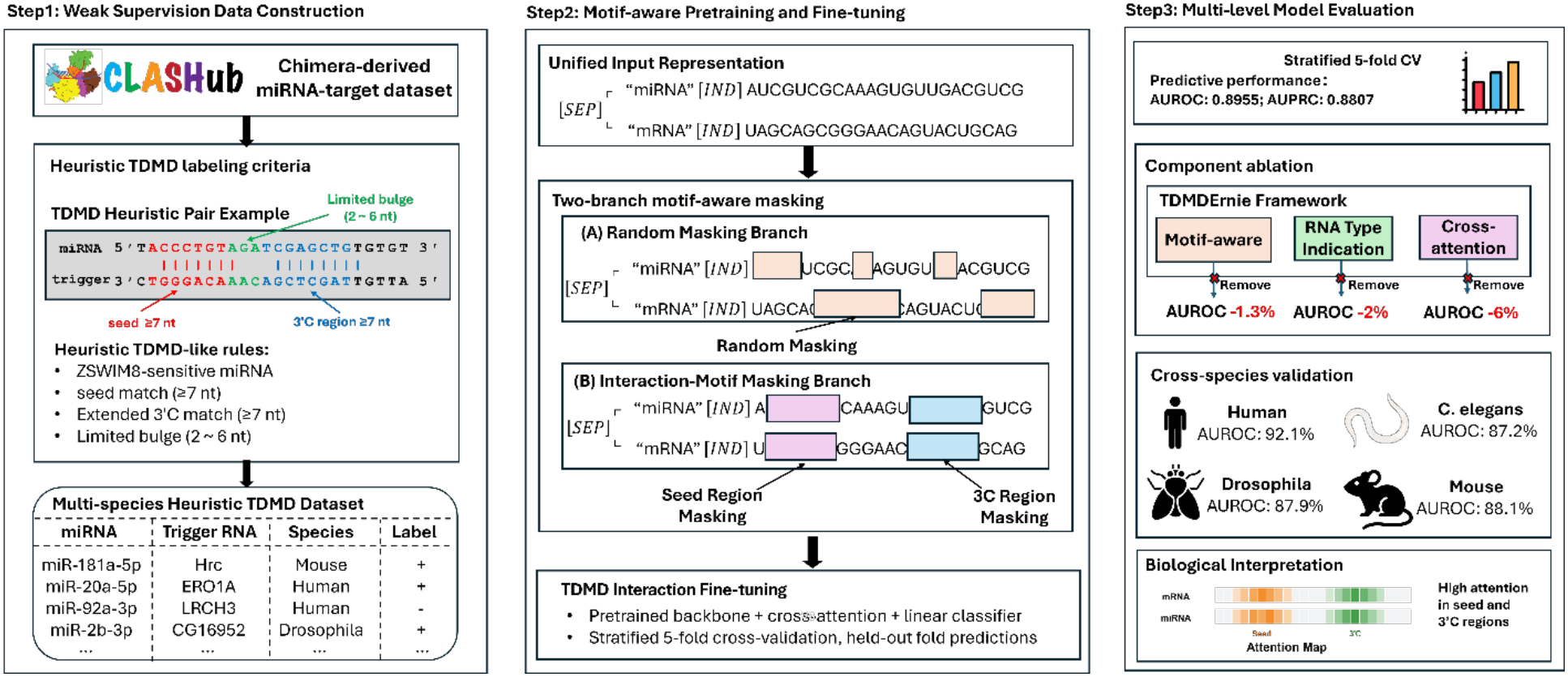
Overview of the TDMDErnie framework. **Step 1:** constructs a multi-species, heuristic-labeled TDMD dataset from CLASHub-derived miRNA-target chimeras using heuristic pairing criteria, including seed pairing, extended 3′ compensatory pairing, and a limited central bulge. **Step 2:** encodes miRNA-trigger pairs in a unified sequence representation and applies two-branch motif-aware domain-adaptive pre-training, followed by fine-tuning for TDMD interaction prediction. **Step 3:** evaluates predictive performance under stratified 5-fold cross-validation and summarizes component ablation, cross-species validation, and attention-based biological interpretation. Orange and green indicate the seed/seed-match and 3′C/3′C-match regions, respectively.

## Materials and methods

### Dataset collection and preprocessing

#### Experimentally validated TDMD dataset

We systematically curated a dataset of experimentally validated TDMD miRNA-trigger interaction pairs from the literature [6, 7, 10, 15, 16, 32–36]. Here, a “trigger” is a target RNA whose binding induces miRNA degradation through TDMD, in contrast to general miRNA-target pairing; a miRNA-trigger pair denotes a miRNA paired with a trigger RNA, whether experimentally validated or only a candidate. We included interactions for which TDMD activity had been directly investigated using established experimental approaches in cell culture or *in vivo* models. In cell culture studies, TDMD is most commonly identified through CRISPR-mediated disruption of endogenous trigger RNAs or their TDMD sites (the miRNA-binding sites within a trigger RNA that induce TDMD), resulting in stabilization of the cognate miRNA without changes in transcription or primary miRNA processing[37, 38]. In vivo studies have confirmed the existence of the TDMD mechanism by knocking out trigger RNAs or core TDMD pathway components (e.g., ZSWIM8 ubiquitin ligase [9, 10]), leading to the loss of programmed miRNA degradation during development. Using these criteria, we define TDMD-positive pairs as miRNA-trigger interactions in which molecular ablation of the trigger RNA or its TDMD site leads to a measurable increase in miRNA abundance. In contrast, TDMD-negative pairs are defined as miRNA-trigger interactions with confirmed binding or regulatory activity that fail to induce miRNA destabilization, serving as negative controls that distinguish TDMD from canonical target repression. We have curated 94 experimentally validated miRNA-trigger pairs summarized in **Table 1**, including 61 TDMD-positive and 33 TDMD-negative interactions across multiple model organisms, such as *C. elegans* [13], *Drosophila* [12], human [37, 38], mouse [9, 10], and virus-encoded trigger RNAs targeting host miRNAs [11], with both canonical and non-canonical TDMD mechanisms. The miRNA and trigger site sequences, TDMD status, and corresponding references are listed in Supplementary Table S1. To ensure data quality and biological fidelity, we retained only interactions supported by direct experimental evidence reported in peer-reviewed studies, explicitly excluding computationally predicted pairs and interactions validated solely by reporter assays in the absence of miRNA stability measurements. This rigorously curated and continuously evolving dataset will provide a high-confidence foundation for fine-tuning, benchmarking, and evaluating our deep learning framework.

**Table 1.**
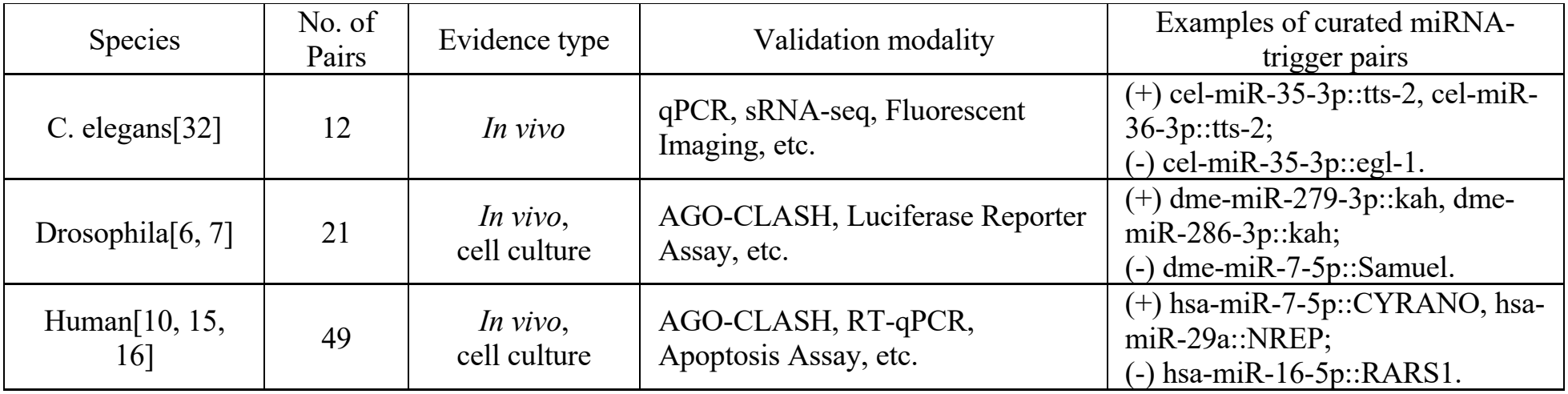
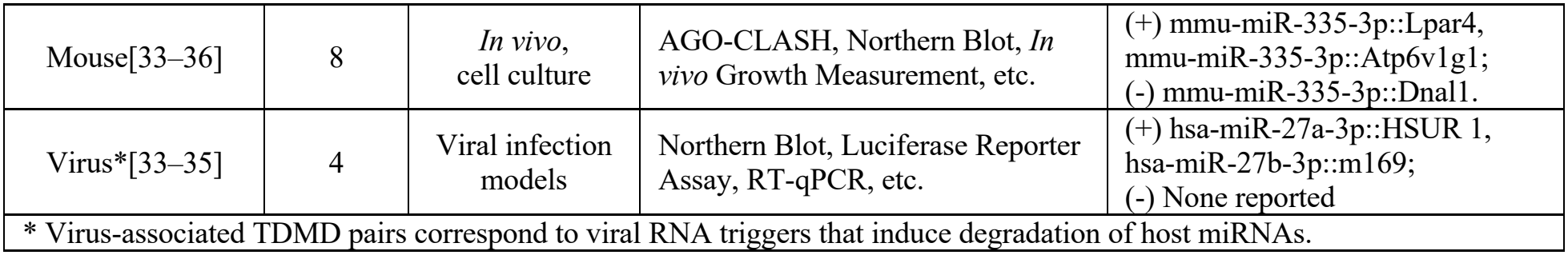
Summary of curated TDMD-positive and TDMD-negative miRNA–trigger pairs across species. Positive pairs correspond to experimentally validated target-directed miRNA degradation (TDMD) interactions, while negative pairs represent miRNA-target interactions with confirmed binding that do not induce miRNA degradation, serving as negative controls.

#### High-confidence heuristic-labeled TDMD dataset

Due to the limited availability of experimentally validated TDMD pairs, we constructed a large-scale high-confidence heuristic-labeled dataset filtered from experimentally detected miRNA-target interactions in CLASHub [39]. The original dataset included 2,602,735 interaction pairs in *H. sapiens*, 2,256,516 in *M. musculus*, 1,093,160 in *D. melanogaster*, and 226,890 in *C. elegans*. Interactions containing non-canonical seed sites were excluded prior to downstream analysis. We then retained only interaction pairs with canonical TDMD-like features. Specifically, an interaction was kept if it contained (i) a ≥7-nt canonical seed match, (ii) a ≥8-nt consecutive 3′ compensatory (3′C) region, and (iii) a bulge of ≤6 nt separating the seed-pairing region from the 3′C region. Up to two G:U wobble pairs were permitted in the 3′C region, whereas seed pairing was restricted to Watson-Crick base pairing except at position 8. After applying these criteria, 5,257 TDMD-like miRNA-target interaction pairs were retained, including 301 in *C. elegans*, 1,102 in *D. melanogaster*, 628 in *H. sapiens*, and 3,226 in *M. musculus*. The remaining seed-matched interactions that did not satisfy these criteria were treated as negative samples. In total, 52,621 negative miRNA-target interaction pairs were collected, including 6,619 in *H. sapiens*, 29,736 in *M. musculus*, 10,872 in *D. melanogaster*, and 5,394 in *C. elegans*. To obtain a balanced dataset for model training and evaluation, 5,257 negative pairs were sampled from this pool, yielding 10,514 pairs in total.

### Input representation and sequence construction

To enable joint modeling of miRNA-trigger interactions and capture cross-sequence dependencies within a unified sequence representation framework, we constructed a heterogeneous input representation to encode the TDMD interaction pairs. Specifically, we model the miRNA-trigger pairs as a unified sequence augmented with explicit type markers. For a miRNA-trigger pair (*X*_*mi*_, *X*_*t*_ ), the input sequence ***x*** was constructed as:

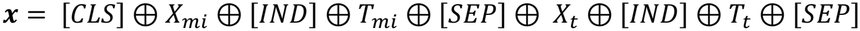

where **⊕** denotes concatenation, *X*_*mi*_ and *X*_*t*_ represent the miRNA and trigger RNA sequences. *T*_*mi*_ and *T*_*t*_ are type-indicator tokens (literal strings of “miRNA” and “mRNA/lncRNA”) for miRNA and triggers, respectively. [*CLS*] is a special classification token used to aggregate the global representation of the input sequence, [*IND*] is an indicator token, and [*SEP*] is a segment delimiter. All inputs were padded/truncated to a fixed maximum length of *L* = 256 tokens (static padding). To preserve spatial and molecular identity, each token ***x***_***i***_ is represented by the sum of token embedding and positional embedding from the backbone language model, while molecular identity is encoded using explicit type-indicator tokens inserted into the input sequence. This design preserves the positional identity of each nucleotide while allowing the shared self-attention layers to compute attention between miRNA and trigger RNA tokens (cross-sequence attention), which captures the cross-molecular dependencies essential for TDMD prediction.

### Domain-adaptive pre-training with motif-aware masking

The backbone adopted the architecture and input format of RNAErnie [19], a 12-layer Transformer encoder (hidden size 768) with single-nucleotide tokenization and RNA-type indicator tokens. Rather than using the released RNAErnie weights, we pre-trained the backbone from random initialization with standard masked language modeling (15% random masking) on approximately 4.39 million mammalian cDNA and non-coding RNA sequences from Ensembl [40]. Standard Masked Language Modeling (MLM) randomly masks tokens, which may not effectively capture the specific pairing rules critical for TDMD, such as seed pairing and 3**′**C region binding. To address this challenge, we performed domain-adaptive pre-training using two masking branches: a standard random masking branch and an interaction-motif masking branch. Given an input sequence ***x***, a masked input sequence 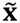 is constructed and passed into the backbone RNA language model *f*_*θ*_ to obtain contextual representations 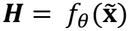. Let ℳ ⊂ {1, …, *L*} denote the set of masked token indices.

During the random MLM process, replacement tokens were sampled only from nucleotide tokens rather than from the full tokenizer vocabulary. This nucleotide-only replacement scheme ensured that corrupted RNA positions remained biologically plausible and prevented the model from solving the task through trivial detection of invalid token types. The MLM objective is defined as:

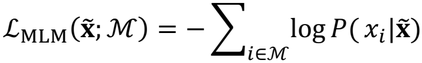

where 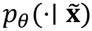 is the model’s token prediction distribution at position *i*. We sample one of two masking branches with equal probability. In the random masking branch, we mask 15% of nucleotide tokens uniformly at random following BERT protocol, producing a masked index set ℳ_rand_. The corresponding loss is:

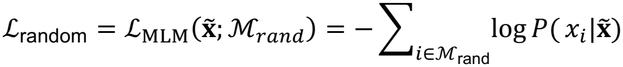

In the interaction-motif masking branch, biologically critical paired regions, including seed-match, bulge-adjacent, and 3**′**C-match regions, were mapped from nucleotide coordinates to token indices in the final input sequence. For each paired motif region, we applied single-side paired masking: only one side of a paired miRNA-trigger region was masked in each corruption event, while the corresponding partner region remained visible. This design preserved cross-region contextual evidence and encouraged the model to infer masked nucleotides from their paired counterpart rather than relying solely on local sequence context.

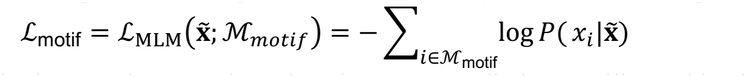

In addition to the standard MLM loss, we introduced a cross-prediction auxiliary objective over paired motif regions. This auxiliary signal encouraged recovery of masked motif tokens using representations informed by the unmasked partner region, thereby strengthening learning of miRNA-trigger pairing dependencies relevant to TDMD. Let *P*_*aux*_ denote the auxiliary nucleotide distribution computed from the partner-region representation *H*_*P*(*i*)_. The cross-prediction loss was defined as:

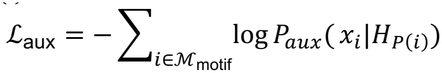

The overall domain-adaptive pre-training objective combined random nucleotide-level MLM and motif-aware MLM losses:

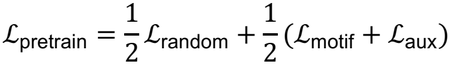

This training strategy preserves general nucleotide-level language modeling while introducing a pairing-aware inductive bias. Single-side masking leaves the paired partner available as contextual evidence, the auxiliary cross-prediction objective increases pressure to use that evidence, and nucleotide-only random replacement prevents the model from solving the corruption task through invalid token-type detection.

### Fine-tuning with heuristic labels and evaluation

Following domain-adaptive pre-training, we fine-tuned the model for the binary classification task (TDMD vs. non-TDMD) on the heuristic-labeled dataset. During fine-tuning and evaluation steps, the model received only the miRNA and trigger RNA sequences. The positions of the seed match, bulge, and 3**′**C pairing in each pair were used solely during pre-training, to select which tokens to mask. Because the heuristic labels are defined by these same pairing features, withholding them prevents the label from being read directly from the input. The pre-trained MLM head was replaced with a randomly initialized linear classification head. The contextual representation of the [*CLS*] token was used as the aggregate sequence representation for classification. The model was optimized to minimize the Cross-Entropy Loss *L*_*CE*_:

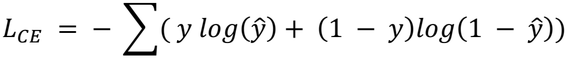

where *y* is the ground truth label (1 for TDMD, 0 for Non-TDMD) and is the predicted probability. Model performance was assessed by stratified 5-fold cross-validation. Within each fold, the training portion was further split into a training set (90%) and a validation set (10%), stratified by label. The checkpoint with the best validation F1-score was selected, ensuring the model balances precision and recall. To assess the generalization ability of the framework, the fine-tuned model was evaluated on the experimentally validated dataset in a zero-shot setting, without any further training on these pairs. Predictions were made at the default classification threshold of 0.5, which was fixed on the heuristic-labeled validation split and was not tuned on the 94 experimentally validated pairs. Performance was summarized by sensitivity, specificity, F1-score, and the Matthews correlation coefficient (MCC). Because the evaluation set is small and class-imbalanced, MCC was used as the primary metric, as it incorporates all four cells of the confusion matrix and has a well-defined null value of zero. 95% confidence intervals were obtained by stratified bootstrap resampling of the 94 pairs with 2,000 replicates.

### Benchmarking Against Existing RNA Language Models and TDMD Prediction Methods

We compared TDMDErnie against two categories of existing computational approaches. The first category is sequence-based RNA models, including a general-purpose language model (Vanilla BERT [41]), a DNA-specialized model (DNABERT [17]), and RNA-specialized foundation models (RNA-FM [18] and ERNIE-RNA [42]). These models were evaluated on the heuristic-labeled dataset to assess the advantages of TDMD-specific representation learning. The second category comprised two published TDMD prediction approaches: the rule-based screening method proposed by Li et al. [15] (hereafter referred to as Li’s rule) and TDMDfinder [16]. These approaches were evaluated on the curated dataset of 94 experimentally validated miRNA-trigger pairs. For Li’s rule, we implemented three published sequence-based criteria: (i) seed pairing at miRNA nucleotides 2-8, with G:U permitted at position 8; (ii) more than eight consecutive base pairs in the 3**′**C region; (iii) a central bulge of 1-6 nucleotides. The four additional criteria of their high-confidence screen depend on CLASH-derived properties that cannot be evaluated for individually curated pairs and were therefore not applied. For TDMDfinder, 41 of the 94 pairs were identified in its published human catalogue and assigned their corresponding reported classifications and pairing features. The remaining 53 pairs were evaluated by reimplementing the published criteria, including at least seven consecutive 3**′**C base pairs and a bulge extension of 2-8 nucleotides. All language-model baselines were fine-tuned on the same stratified 5-fold splits as TDMDErnie. They received only the miRNA and trigger RNA sequences as input, without motif coordinates, bulge sizes, seed-match types, or 3**′**C pairing lengths.

### Implementation details

All models were implemented in PyTorch using the Hugging Face Transformers framework. All experiments were conducted on NVIDIA B200 GPUs. Randomness was controlled using a random seed (42) for dataset shuffling and masking operations. Ablation models were evaluated under the same 5-fold splits by removing motif-aware pre-training, RNA-type indicators, or cross-sequence attention, respectively. In the variant without motif-aware pre-training, single-side paired motif masking and the auxiliary cross-prediction objective were removed and replaced by standard random masking. In the variant without RNA-type indicators, the type tokens were omitted from the input in both pre-training and fine-tuning. In the variant without cross-sequence attention, the miRNA and trigger RNA sequences were encoded separately by the same encoder and the two first-position representations were concatenated for classification. Differences between the full model and each ablated variant were assessed using two-sided paired t-tests across the five folds.

## Results

### Baseline Comparison on the Heuristic-Labeled Dataset

We first evaluated TDMDErnie against four sequence-only baseline models (Vanilla BERT, DNABERT, RNA-FM, and ERNIE-RNA) on the heuristic-labeled dataset using the same stratified 5-fold splits (**Table 2**). TDMDErnie consistently outperformed all baseline models across all four evaluation metrics, achieving an AUROC of 0.8955 ± 0.0103, AUPRC of 0.8807 ± 0.0130, F1-score of 0.8270 ± 0.0134, and accuracy of 0.8156 ± 0.0128. Compared with the best sequence-only baseline, ERNIE-RNA, TDMDErnie improved AUROC by 0.0773 and AUPRC by 0.0832, respectively. Both RNA-specialized models (RNA-FM and ERNIE-RNA) generally outperformed Vanilla BERT and DNABERT, highlighting the benefits of RNA-specific representations. These findings demonstrate that TDMDErnie more effectively distinguishes heuristic TDMD-like interactions from heuristic negatives, supporting the value of incorporating TDMD-specific pairing knowledge and motif-aware pre-training into RNA language modeling.

**Table 2.** Performance comparison of TDMDErnie and baselines on the heuristic-labeled dataset using stratified 5-fold cross-validation. Results are presented as mean ± standard deviation across five folds. AUROC, area under the receiver operating characteristic curve; AUPRC, area under the precision–recall curve.

| **Model** | **AUROC** | **AUPRC** | **F1-score** | **Accuracy** |
|---|---|---|---|---|
| **Vanilla BERT** | 0.7767 ± 0.0175 | 0.7528 ± 0.0153 | 0.7165 ± 0.0176 | 0.7108 ± 0.0171 |
| **DNABERT** | 0.7499 ± 0.0104 | 0.7318 ± 0.0115 | 0.6871 ± 0.0115 | 0.6834 ± 0.0094 |
| **RNA-FM** | 0.8172 ± 0.0073 | 0.7924 ± 0.0112 | 0.7498 ± 0.0077 | 0.7474 ± 0.0043 |
| **ERNIE-RNA** | 0.8182 ± 0.0071 | 0.7975 ± 0.0081 | 0.7451 ± 0.0087 | 0.7407 ± 0.0081 |
| **TDMDErnie** | **0.8955 ± 0.0103** | **0.8807 ± 0.0130** | **0.8270 ± 0.0134** | **0.8156 ± 0.0128** |

### Species-Specific Performance of TDMDErnie on the Heuristic-Labeled Dataset

We further evaluated the cross-species performance of TDMDErnie by stratifying the held-out predictions from 5-fold cross-validation across four species, including *C. elegans* (602), *Drosophila* (2,204), human (1,256), and mouse (6,452). This analysis aimed to assess the consistency of model performance across species with distinct evolutionary backgrounds and dataset sizes. As shown in Figure 2A, TDMDErnie demonstrated strong performance across all four species, with AUROC values ranging from 0.872 to 0.921. Our proposed model achieved the highest AUROC in human (0.921), followed by mouse (0.881), *Drosophila* (0.879), and *C. elegans* (0.872). AUPRC showed a similar pattern, with the highest performance in human and comparable results among the other three species. Although accuracy and F1-score were relatively lower than AUROC and AUPRC, these metrics remained consistent across species. Notably, the larger mouse dataset did not achieve the highest predictive performance, suggesting that the overall results were not determined solely by the dominant species. We further examined the distributions of predicted TDMD-like probabilities for heuristic-positive and heuristic-negative interactions across species (Figure 2B). Across all four species, heuristic-positive interactions generally received high predicted probabilities, whereas heuristic-negative interactions exhibited substantially lower median scores, indicating effective discrimination between the two classes. Nevertheless, a subset of heuristic-negative interactions received high predicted probabilities, contributing to false-positive classifications. These findings demonstrate that TDMDErnie maintains consistent performance across multiple species in distinguishing heuristic TDMD-like interactions from heuristic negatives, supporting the robustness of its learned sequence representations across diverse biological contexts.

**Figure 2.**
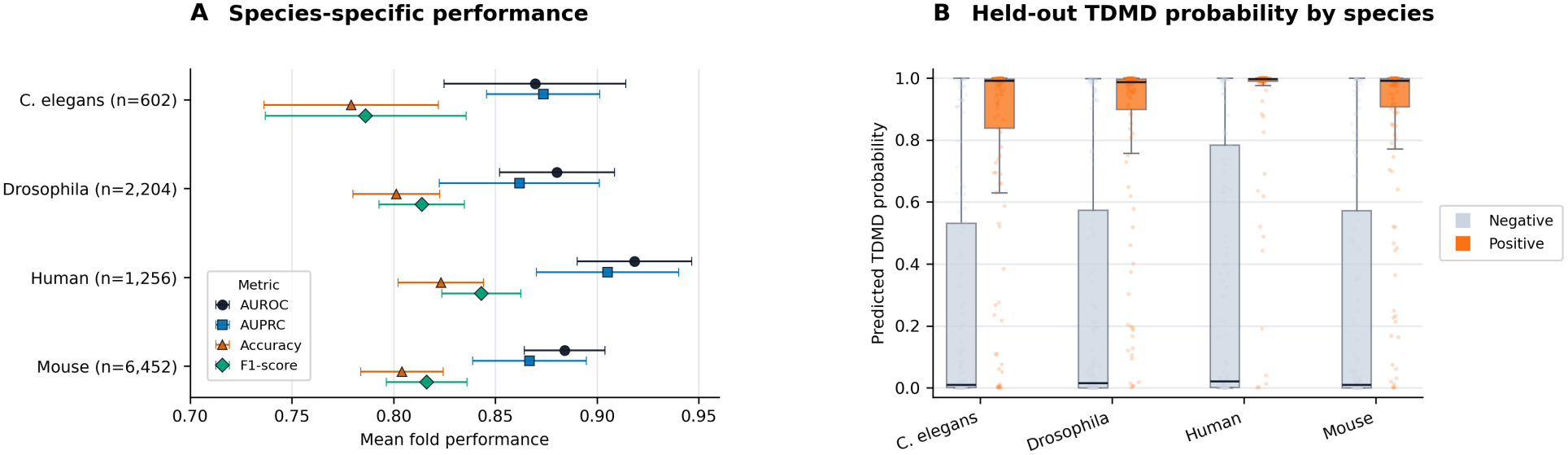
Species-specific predictive performance and probability distribution of TDMDErnie. (A) Performance across four species based on held-out predictions from stratified 5-fold cross-validation. Points represent mean performance across folds, and error bars indicate standard deviation. (B) Distribution of predicted TDMD-like probabilities for heuristic-positive and heuristic-negative interactions across species, aggregated from the held-out folds. Heuristic-positive interactions generally received higher predicted probabilities, whereas a subset of heuristic-negative interactions exhibited elevated scores, indicating potential false-positive predictions.

### Ablation Analysis of Model Components in TDMDErnie

To investigate the contribution of the key pre-training and architectural components of TDMDErnie, we conducted ablation experiments by individually removing motif-aware pre-training, RNA-type indicators, or cross-sequence attention, using identical stratified 5-fold cross-validation splits (Figure 3). The full model achieved an AUROC of 0.896, an AUPRC of 0.881, and an accuracy of 0.816. Removing motif-aware pre-training, which comprises single-side paired motif masking and the auxiliary cross-prediction objective, resulted in a modest reduction in AUROC (ΔAUROC = −0.013; paired t-test, p = 0.0325), while the decreases in AUPRC (−0.013; p = 0.1029) and accuracy (−0.013; p = 0.0802) were not statistically significant. Removing the RNA-type indicator produced a decrease of similar magnitude, which was significant for AUROC (−0.012; p = 0.0107) and accuracy (−0.010; p = 0.0426) but not for AUPRC (−0.011; p = 0.0656). Notably, removing cross-sequence attention resulted in the most pronounced performance degradation, with reductions of 0.084 in AUROC (p < 0.0001), 0.080 in AUPRC (p < 0.0001), and 0.079 in accuracy (p = 0.0003) (Figure 3A). Consistent with these findings, fold-paired comparisons showed that the full model achieved a higher AUROC than each ablated variant in all five folds, with the largest improvements attributable to cross-sequence attention (Figure 3B). These results indicate that explicit cross-sequence interaction modeling provides the greatest improvement in distinguishing heuristic TDMD-like interactions from heuristic negatives, with smaller contributions from RNA-type indicators and motif-aware pre-training.

**Figure 3.**
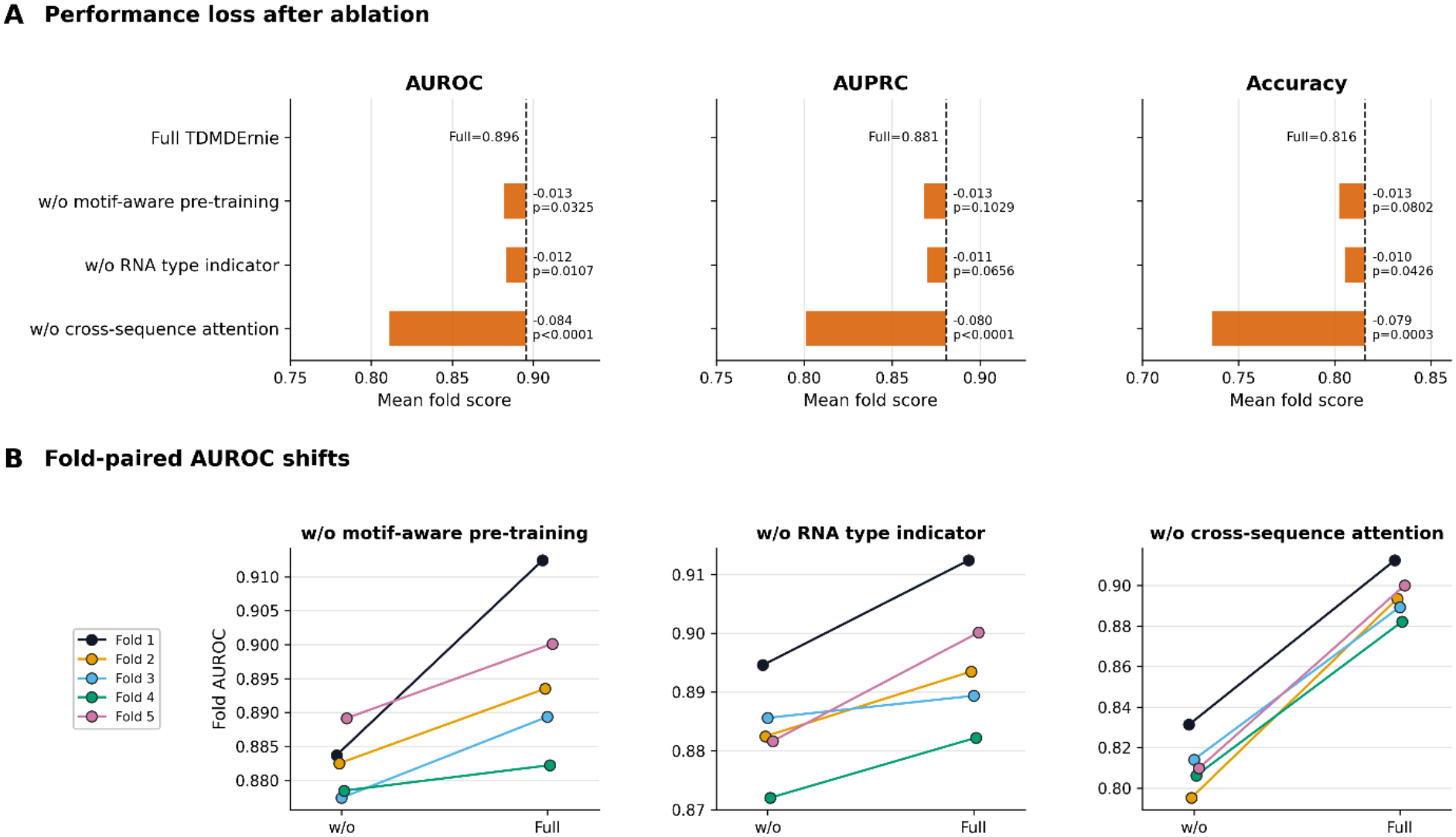
Ablation analysis of key TDMDErnie components under stratified 5-fold cross-validation. (A) Performance changes after removing motif-aware pre-training, RNA type indicator, or cross-sequence attention. Dashed vertical lines indicate the performance of the full model, and annotated values represent performance differences and corresponding p-values from paired t-tests. (B) Fold-paired AUROC comparisons between the full model and each ablated variant across five cross-validation folds. Each connected pair represents performance on the same held-out fold.

### Interpretability Analysis of Cross-Sequence Attention in TDMDErnie

To further interpret whether TDMDErnie captures biologically relevant pairing patterns underlying TDMD, we analyzed the learned cross-sequence attention weights between miRNA and trigger RNA sequences (Figure 4). The miRNA attention map (left) revealed elevated attention weights within the seed region (positions 2-8), as further supported by the position-wise distributions showing higher median attention in this region relative to downstream positions. This indicates that the model primarily relies on the miRNA seed region as the anchoring signal for recognizing TDMD-relevant interactions. In contrast, the trigger RNA attention map (right) exhibited a clear bimodal pattern, with increased attention concentrated in the seed-match region and a second, smaller enrichment within the 3′C-match region (nucleotides 16-22). Notably, the attention distributions differed between the two RNA components: miRNA-side attention was predominantly concentrated within the seed region, whereas trigger RNA-side attention highlighted both seed-match and 3′C-match regions. This asymmetric attention pattern is consistent with the intended role of motif-aware pre-training in promoting the learning of intermolecular sequence dependencies. These findings suggest that TDMDErnie learns biologically relevant sequence-interaction patterns without requiring explicit motif annotations during inference.

**Figure 4.**
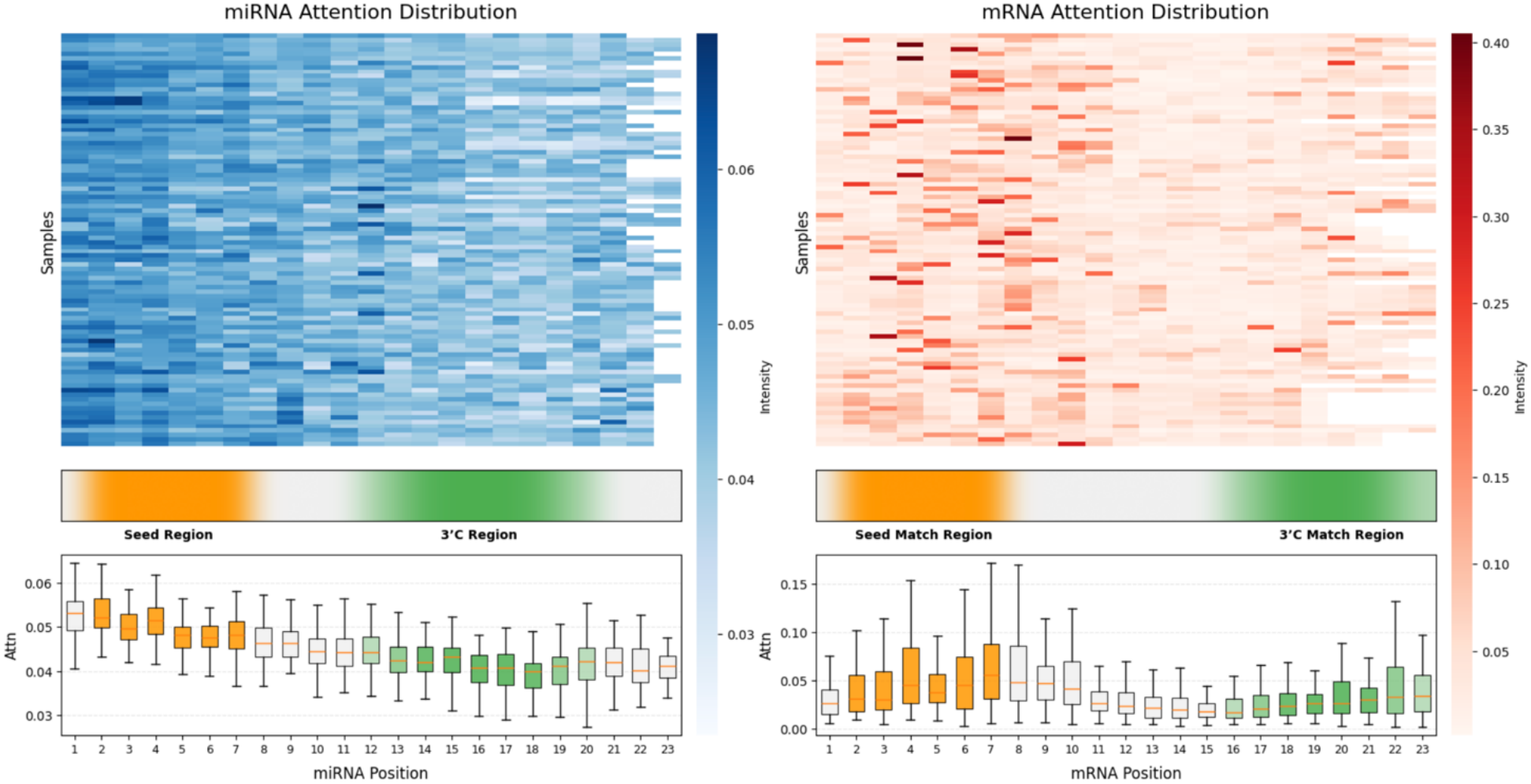
Attention maps learned by TDMDErnie highlighting TDMD-relevant pairing regions. The upper panels display the aggregated attention heatmaps for miRNA (left) and trigger RNA (right) sequences, where darker colors indicate higher attention weights. The middle schematic bars highlight the seed/seed-match region (orange) and the 3′C/3′C-match region (green) aligned with the sequence positions. The lower panels present box plots quantifying the distribution of attention weights at each position across all samples. Box plots depict the median (center line), upper and lower quartiles (box limits), and 1.5 IQR (whiskers). The background colors in the box correspond to the functional regions in the central schematic bar.

### Performance of TDMDErnie on Experimentally Validated TDMD Pairs

To further assess the predictive performance of TDMDErnie on experimentally validated TDMD interactions, we benchmarked it against two published approaches, TDMDfinder [16] and Li’s rule [15], using a curated dataset of 94 experimentally validated miRNA-trigger pairs (61 TDMD-positive, 33 TDMD-negative). All three methods were evaluated without training or threshold optimization on the experimentally validated benchmark (Table 3). TDMDErnie achieved the highest Matthews correlation coefficient (MCC = 0.330; 95% CI: 0.100–0.538), outperforming TDMDfinder (MCC = 0.067) and Li’s rule (MCC = 0.073). Specifically, TDMDfinder demonstrated relatively high sensitivity (0.787) but low specificity (0.273), whereas Li’s rule exhibited higher specificity (0.818) at the expense of substantially lower sensitivity (0.246). In comparison, TDMDErnie achieved the highest sensitivity (0.869) with higher specificity (0.424) than TDMDfinder, identifying 53 of 61 TDMD-positive interactions while correctly excluding 14 of 33 TDMD-negative interactions. Although TDMDErnie also achieved the highest F1-score (0.797), this metric should be interpreted cautiously given the predominance of positive interactions (64.9%) in the benchmark, for which an all-positive classifier would achieve an F1-score of 0.787. Collectively, these results indicate that TDMDErnie provides improved classification performance at the evaluated decision threshold, supporting its potential utility for identifying candidate TDMD interactions beyond conventional rule-based screening approaches.

**Table 3.**
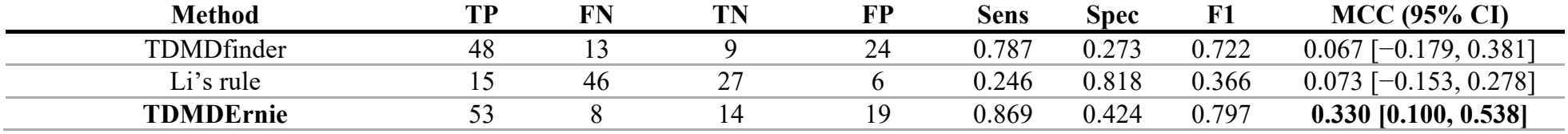
Performance comparison of TDMDErnie and published rule-based methods on 94 experimentally validated miRNA-trigger pairs. Performance was evaluated using true positives (TP), false negatives (FN), true negatives (TN), false positives (FP), sensitivity (Sens), specificity (Spec), F1-score, and Matthews correlation coefficient (MCC). The 95% confidence intervals (CIs) for MCC were estimated using stratified bootstrap resampling.

## Discussion

The scarcity of experimentally validated miRNA-trigger interactions remains a major barrier for developing computational approaches to predict TDMD. In this study, we developed TDMDErnie, a biologically informed RNA language modeling framework that integrates heuristic-based weak supervision with motif-aware domain-adaptive pre-training to address this challenge. By leveraging established TDMD-associated pairing criteria to construct a large-scale heuristic-labeled dataset, TDMDErnie enables the learning of TDMD-relevant sequence representations without relying on extensive experimentally validated training examples. Our results demonstrated that TDMDErnie consistently outperformed general-purpose and RNA-specific language models (e.g., RNA-FM and ERNIE-RNA) on the heuristic-labeled benchmark, achieving an AUROC of 0.896 and maintaining relatively consistent performance across four species. These findings highlight the potential of integrating biological knowledge with RNA language models to characterize complex miRNA-trigger pairing patterns under data-scarce conditions..

A key methodological contribution of TDMDErnie is its motif-aware pre-training strategy, which incorporates single-side paired motif masking and an auxiliary cross-prediction objective to facilitate the learning of intermolecular sequence dependencies. Unlike conventional masked language modeling, which primarily relies on random nucleotide masking, our approach explicitly incorporates TDMD-associated pairing information by masking one side of a paired region while preserving its complementary partner. This design encourages the model to learn relationships between functionally relevant sequence regions, particularly the miRNA seed and 3′C regions. Ablation experiments further demonstrated the complementary contributions of motif-aware pre-training, RNA-type indicators, and cross-sequence attention, with cross-sequence attention modeling producing the largest performance improvement. Beyond predictive performance, the attention analysis provided insights into the biological relevance of the representations learned by TDMDErnie. The model exhibited elevated attention within the miRNA seed region and enrichment in both the seed-match and 3′C regions of the trigger RNA, consistent with established TDMD pairing characteristics [8]. Although attention weights do not directly establish the functional importance of individual nucleotides, these patterns support the biological plausibility of the learned representations and suggest that motif-aware pre-training may facilitate the recognition of TDMD-associated sequence features without requiring explicit motif annotations during inference.

Importantly, evaluation on 94 experimentally validated miRNA-trigger pairs provided additional evidence of the potential utility of TDMDErnie beyond the heuristic-labeled benchmark. Compared with two published rule-based approaches, TDMDErnie presented the highest sensitivity (0.869) and MCC (0.330), correctly identifying 53 of 61 experimentally validated TDMD interactions. These findings suggest that learned sequence representations may provide advantages over fixed pairing criteria for identifying candidate TDMD triggers. Nevertheless, the model’s specificity remained modest (0.424), suggesting that sequencing-pairing features alone may not fully distinguish functional TDMD interactions from non-TDMD interactions. This distinction is particularly important because TDMD activity depends not only on sequence complementarity but also on additional molecular and cellular determinants. Accordingly, TDMDErnie may be most useful as an initial computational screening approach to prioritize candidate interactions for subsequent experimental investigation, rather than as a definitive predictor of functional TDMD activity.

Several limitations should be acknowledged. First, the heuristic labels were generated using established TDMD-associated pairing criteria rather than direct experimental evidence of miRNA degradation. Consequently, the model may preferentially learn canonical pairing architectures and exhibit reduced sensitivity to non-canonical TDMD interactions, including those involving atypical seed complementarity, extensive bulges, or limited 3′ pairing. Second, the experimentally validated benchmark comprised only 94 interactions, resulting in considerable uncertainty in performance estimates and limiting comprehensive evaluation across species and distinct TDMD mechanisms. In addition, a subset of these interactions originated from studies underlying the rule-based methods used for comparison, potentially introducing selection bias and limiting the independence of the benchmark. Third, although TDMDErnie demonstrated strong discrimination of heuristic TDMD-like interactions, its modest performance on experimentally validated pairs indicates that additional biological information may be necessary to improve generalization to functional TDMD activity. Future studies could incorporate RNA secondary structure, thermodynamic stability, AGO-associated structural features, and cellular context to better characterize the molecular determinants of TDMD. Expanding experimentally validated datasets, including non-canonical interactions and experimentally confirmed negative controls, will also be essential for improving model calibration, assessing generalizability, and enabling prospective experimental validation of predicted TDMD triggers.

## Conclusion

In this work, we developed TDMDErnie, a biologically informed deep learning framework for TDMD prediction. By combining domain-adaptive pre-training, motif-aware masking, and explicit cross-sequence modeling, TDMDErnie addresses the limited availability of labeled TDMD data and improves the discrimination of TDMD-like and non-TDMD interactions compared with existing RNA language models. Evaluation on experimentally validated miRNA-trigger pairs further demonstrated improved classification performance over existing published approaches. Attention analysis revealed biologically relevant patterns highlighting the miRNA seed and 3′C regions, consistent with established TDMD mechanisms. Although further experimental validation and model refinement are needed to improve generalization to functional TDMD interactions, these findings highlight the potential of integrating biological knowledge with RNA language modeling to facilitate TDMD trigger discovery and provide a foundation for future investigations of miRNA degradation mechanisms.

## ACKNOWLEDGMENTS

This work was supported by the University of Florida Health Cancer Center Pilot Grant [AGR DTD 01-30-2015]; the Florida Department of Health William G. “Bill” Bankhead, Jr., and David Coley Cancer Research Program [AWD19264]; the National Institute of General Medical Sciences [R35GM128753].

